# Upper-limb immobilisation following shoulder surgery induces substantial skeletal muscle atrophy and incomplete recovery: a clinical case study

**DOI:** 10.64898/2026.12.02.770468

**Authors:** Stian F. Christiansen, Truls Raastad, Olivier R. Seynnes, Adam P. Sharples, Daniel C. Turner

**Author notes:** Correspondence: Daniel C. Turner.

## Abstract

Surgery-associated skeletal muscle (SkM) disuse often differs from experimentally induced disuse, yet the physiological, cellular, and molecular responses to upper-limb immobilisation (ULI) following orthopedic shoulder surgery remain unknown. This case study characterised responses to ULI following Type II superior labrum anterior-to-posterior (SLAP) repair involving 4 weeks of immobilisation and 8 weeks of postoperative recovery. A unique opportunity was also available to qualitatively compare ULI with a period of experimental lower-limb immobilisation (LLI) in the same individual. Arm lean soft tissue mass (LSTM), myofibre cross-sectional area (fCSA), fibre type composition, elbow flexion maximal voluntary contraction (MVC) together with gene expression and mitochondrial-associated markers, were assessed. Following 4 weeks of ULI, arm LSTM decreased by 11.9%, fCSA by 32.4%, and elbow flexion MVC by 29%, accompanied by a shift towards a greater proportion of MyHC I-I/IIa fibres and a reduced proportion of MyHC IIa fibres. Recovery remained incomplete after 8 weeks, with persistent deficits in LSTM (−11.7%), fCSA (−16.5%), and MVC (−25%). Comparisons with previously characterised LLI and published anterior cruciate ligament reconstruction (ACLR), data demonstrated divergent molecular and mitochondrial-associated responses despite some shared transcriptional changes. Notably, *NMRK2, PFKFB3, APLN, CREB5*, and *MXRA5* exhibited concordant directional responses across ULI, LLI, and ACLR datasets. Although interpretation should be tempered by the single-case design and the differences between interventions, these findings demonstrate that surgery-associated ULI induces substantial adverse SkM remodeling and highlight the importance of considering the clinical context when interpreting the physiological and molecular responses to SkM disuse.

**NEW & NOTEWORTHY:** Surgery-associated upper-limb immobilisation following a Type II SLAP repair resulted in substantial skeletal muscle atrophy and incomplete recovery after 8 weeks of rehabilitation. The unique availability of previously characterised experimental lower-limb immobilisation data from the same individual provided valuable within-subject context and revealed divergent molecular responses despite several shared transcriptional changes. These findings highlight the importance of considering clinical context when interpreting disuse-induced muscle maladaptation.

## Introduction

Skeletal muscle (SkM) size and function are major determinants of physical capacity, healthspan, and all-cause mortality (1-3). Consequently, SkM loss during prolonged disuse is of considerable concern (4-9).

Experimental lower-limb immobilisation (LLI) induces SkM atrophy within days and remains one of the most widely utilised human disuse models (4-10). Experimental upper-limb immobilisation (ULI) offers a practical alternative, overcoming constraints associated with LLI (e.g., restricted ambulation and participant compliance). However, ULI studies have largely examined whole-muscle or systemic outcomes, and the underlying cellular and molecular responses remain poorly characterised.

Immobilisation following orthopedic surgery such as anterior cruciate ligament reconstruction (ACLR) often results in greater SkM atrophy than experimental LLI, accompanied by pronounced and distinct transcriptional alterations (11-13). Whether upper-extremity surgery elicits similar responses, and the extent to which these reflect disuse or pathology per se, remains unknown. Equally, the recovery response to surgical ULI-induced disuse is also of clinical concern.

Type II superior labrum anterior-to-posterior (SLAP) lesions are a common shoulder injury requiring surgical repair and prolonged postoperative immobilisation. Although postoperative ULI is frequently prescribed following Type II SLAP repair, the magnitude and time course of muscle atrophy, together with the associated physiological, cellular, and molecular responses, have not been characterised.

To address this, we studied an individual who had previously participated in our experimental LLI study (4) and subsequently underwent arthroscopic repair of a Type II SLAP lesion requiring postoperative ULI. This provided a unique opportunity to characterise the physiological, cellular, and molecular responses to postoperative ULI and to compare these responses with those previously observed during experimental LLI in the same individual. Comparison with ACLR was also undertaken to provide clinical context (11). The aim was therefore to characterise the physiological, cellular, and molecular responses to SLAP repair-associated ULI and recovery, and to qualitatively compare these responses with experimental LLI and ACLR.

## Methods

All methodological procedures previously described (4) were employed herein with some modifications reported in the relevant methods sections below. Where applicable, identical protocols, equipment, and analytical approaches previously described (4) were applied herein with the exception of performing upper- versus lower-limb immobilisation with a longer period of ULI and using quantitative polymerase chain reaction (qPCR) rather than RNA-sequencing (RNA-seq) for assessment the transcriptional response.

### Ethical approval and consent

Ethical approval for the LLI study (4) was granted by the Regional Committees for Medical and Health Research Ethics (REK; Application ID 227924), and the study was registered with the Norwegian Agency for Shared Services in Education and Research (Sikt; reference number 627824). All procedures adhered to the Declaration of Helsinki, and written informed consent was obtained prior to participation. The ULI and biopsy procedures were performed in relation to arthroscopic repair of a Type II SLAP lesion. The participant was fully informed of the procedures, associated risks, and intended scientific use of the samples, and provided written informed consent for the collection, storage, and use of muscle tissue prior to participation. The participant was also one of the investigators of the study and therefore had a full understanding of the experimental procedures and their intended application. To minimise potential bias, subsequent sample processing and data analysis were performed blinded by the other investigators. No coercion or undue influence was present at the time of consent.

### Arm immobilisation

The participant (31 yrs, 74.2 kg, 184.8 cm, 21.7 kg/m^2^) underwent ULI of the dominant arm following surgical repair of a Type 2 SLAP lesion performed 381 days after completion of the LLI protocol previously described (4). Post-surgical care required 4 weeks of sling immobilisation with the elbow fixed at 90° flexion, with movement restricted to unloaded abduction and external rotation exercises. Following immobilisation, a rehabilitation programme was implemented consisting of assisted bodyweight exercise and progressive low-load resistance exercises at the Norwegian Olympic Sports Centre (Olympiatoppen, Oslo, Norway). SkM size was assessed 2 days prior to surgery (PRE), after 2 weeks (POST-2) and 4 weeks (POST-4) of immobilisation, and after 8 weeks of recovery (REC). SkM strength was also assessed at all timepoints except at POST-2 to reduce risk of further complications following surgery. SkM biopsies were obtained from the immobilised arm at POST-2, POST-4 and REC. A pre-surgery biopsy was not obtained from the immobilised arm to avoid any potential interference with the surgical procedure. Therefore, the PRE-biopsy (obtained 3 days prior to surgery) of the non-immobilised (non-dominant) contralateral arm served as the control for both arms during cellular and molecular analyses. Prior to surgery, the non-immobilised and immobilised arms were similar in LSTM and strength, supporting the assumption of comparable molecular characteristics between limbs. ULI at POST-2 and REC was subsequently compared with LLI at POST-2 and REC (4). Although the recovery periods were intentionally closely matched between ULI (56 days) and LLI (54 days), comparisons should be interpreted cautiously due to differences in the preceding duration of immobilisation (4 weeks for ULI versus 2 weeks for LLI) and the differing rehabilitation constraints associated with postoperative ULI. However, the clinical nature of the ULI model provided a unique opportunity to compare postoperative ULI with previously characterised experimental LLI in the same individual.

### Assessment of muscle size and strength

#### Arm lean soft tissue mass (LSTM)

Arm LSTM was assessed using dual-energy X-ray absorptiometry (DXA; Lunar iDXA, enCORE software version 18; GE Healthcare, Chicago, USA). Total LSTM was defined as all LSTM distal to the glenohumeral joint and subdivided into upper and lower arm portions using a perpendicular line at the elbow joint. For contextual comparison, previously published lower-limb DXA data from the same participant were obtained from (4) using identical acquisition and analytical procedures. All images were analyzed in a blinded manner.

#### Muscle size

Biceps brachii (BB) muscle thickness (mT) of both immobilised and non-immobilised arms was assessed using B-mode ultrasonography (MACH 30; Hologic SuperSonic Imagine™, Aix-en-Provence, France) with an L10-2 linear transducer whilst standing in the anatomical position. Ultrasound video was acquired at 55 Hz along the proximal–distal axis of the muscle belly, resulting in 312 ± 87 frames across all scans (3 × scans per timepoint). BB mT was defined as the linear distance between the superficial aponeurosis and the most superficial point of the humerus and was analysed using Medical Imaging ELEments DICOM Software (Miele-LXIV, macOS version 13.5).

#### Muscle strength

Maximal voluntary contraction (MVC) at 90° elbow flexion (3 × repetitions per timepoint) was assessed following familiarization using an isokinetic dynamometer (HUMAC NORM; Computer Sports Medicine inc, Massachusetts, USA). The greatest torque acquired (using AcqKnowledge software, version 4.4.2: BIOPAC Systems, Inc., Knivsta, Sweden) was recorded as MVC. For contextual comparison with LLI, previously reported isometric knee extension MVC data collected at the same joint angle (90°) from the same participant following lower-limb immobilisation were obtained from (4).

#### Assessment of histological and molecular outcomes

##### Skeletal muscle biopsies

SkM biopsies were obtained from the BB (220 ± 23 mg; comparable to 204 ± 37 mg yields previously obtained from the VL during LLI, (4) under local anaesthesia (Xylocaine with 10 mg/ml lidocaine with 5 µg/ml adrenaline, AstraZeneca, Södertälje, Sweden) using a modified Bergström technique (6 mm Pelomi-needle, Albertslund, Denmark) with manual suction as previously described (4). A portion of tissue was embedded in optimal cutting temperature compound (CellPath, Chemi-Teknik AS, Oslo, Norway), rapidly frozen in isopentane (Sigma-Aldrich, Oslo, Norway) pre-cooled in liquid nitrogen (LN_2_) and stored at -80°C for subsequent immunohistochemical (IHC) analysis. Remaining tissue was rinsed in ice-cold saline (0.9% NaCl, Braun, Melsungen, Germany), cleared of visible fat, connective tissue and blood vessels. Tissue was then snap-frozen in LN_2_ and stored at -80°C for downstream RNA, DNA, and protein analyses.

#### Immunohistochemistry

SkM tissue was cryosectioned (8 μm thickness) at -20°C using a microtome (Leica Biosystems GmbH, Heidelberger, Germany) and mounted onto Superfrost Plus Microscope Slides (Fisherbrand™ Fisher Scientific, Oslo, Norway). All blocking and washing steps are reported in Turner et al., (2026) (4). Following blocking, sections were incubated overnight at 4°C in a cocktail of primary antibodies against dystrophin, myosin heavy chain (MyHC) I, and MyHC IIx) before incubating for 1 h at room temperature secondary antibodies. All antibodies are provided in **supplementary table 1**. Finally, sections were mounted with coverslips using ProLong Gold Antifade Mountant with DAPI (4′,6-diamidino-2-phenylindole). Muscle cross-sections were imaged using tile scan confocal microscopy as previously described (4). Images were analyzed using Myovision 2.0 software (14) to determine fCSA and fiber-type distribution. Fibers were classified as MyHC I-I/IIa (MyHC I and I/IIa hybrids), MyHC IIa, or MyHC IIax/IIx (MyHC IIa/IIx hybrids and IIx). Fiber counts are provided in **supplementary table 2**. Since MyHC IIx immunolabelling was only performed in the ULI samples, distribution of MyHC I-I/IIa, MyHC IIa, and MyHC IIax/IIx fibres was reported for ULI, whereas previously published LLI data only reported distribution of MyHC I and average MyHC II fibres (4).

#### Gene transcription

RNA isolation and specification methods are the same as reported previously (4). RT-qPCR reaction preparation (15 ng RNA in 9.5 μl), amplification, and analytical methods are also described in our previous work (4, 15-17). Transcription of target genes (**supplementary table 3**) was calculated using the ΔΔCt method, normalised to the reference gene *RPL13A* (mean Ct: 16.6 ± 0.27, CV: 1.6%; amplification efficiency: 95.0 ± 0.46%) and the PRE sample of the non-immobilised control arm. Mean amplification efficiency across genes of interest was 91.7 ± 0.68%, which was comparable to that of the reference gene, supporting the validity of relative quantification. Genes exhibiting the largest increases or decreases in expression after LLI in (4) were selected for analysis. Comparisons between ULI and previous LLI (4) and ACLR (11) focused on concordance in the direction of change rather than fold-change magnitude due to methodological differences between RT-qPCR and RNA-seq.

#### Mitochondrial DNA analysis

Mitochondrial DNA (mtDNA) content was determined by RT-qPCR as the ratio of mtDNA to nuclear genomic DNA (gDNA), using the ΔΔCt method relative the PRE sample of the non-immobilised control arm. For contextual comparison, mtDNA responses were qualitatively compared with previously published LLI data from the same participant analysed using identical methodologies (4). Briefly, mtDNA content was calculated as the mean of mitochondrial targets (*MT-RNR2*, D-loop region, *MT-CYB*) and gDNA as the mean of nuclear targets (*B2M* and *HBB*) (**supplementary table 3**). Sample processing, reaction preparation, and qPCR amplification steps are also described previously (4). Amplification efficiency across the genes of interest were 91.6 ± 1%, and specificity was confirmed by single peaks at the melt curve analysis.

#### Western blot

Protein extraction, quantification, and immunoblotting for total oxidative phosphorylation (OXPHOS) and citrate synthase (CS) were performed as previously described (4). After overnight incubation, membranes were immunolabelled with secondary antibodies. All antibodies are provided in **suppementary table 1**. Membranes were subsequently incubated with chemiluminescent substrate (SuperSignal™ Thermo Scientific) followed by protein band detection and analysis using the ChemiDoc MP imaging system (Bio-Rad) and Image Lab software (version 6.1, Bio-Rad). Protein abundance was normalised to total lane protein using stain free-technology and expressed relative to own PRE sample derived from the non-immobilised control arm. Total OXPHOS protein abundance was calculated as the average abundance of the five ETC complexes for the respective limb and timepoint. All samples were run in duplicate across two separate gels, and mean values were used for analysis. The average % CV for total protein loaded across lanes was 32% for OXPHOS and 27% for CS with 2% in average total protein loaded between duplicate gels.

## Results

### Physiological responses

#### Arm lean soft tissue mass (LSTM)

Total LSTM of the immobilised arm declined by 11.9% at POST-2, with a similar reduction maintained at POST-4 (−11.4%) and REC (−11.7%) (**figure 1A**). The non-immobilised arm remained unchanged at POST-2 (−0.1%) but slightly declined at POST-4 (−3.0%) and REC (−4.5%) (**figure 1A**). Proximal LSTM of the immobilised arm progressively declined by - 11.5% at POST-2 and -14.2% at POST-4 with no restoration after REC (−14.5%) (**figure 1B**). The non-immobilised arm exhibited smaller, progressive reductions across the same period (−1.5% POST-2, −3.4% POST-4, −6.2% REC) (**figure 1B**). In the distal segment, LSTM of the immobilised arm decreased by −12.6% at POST-2 which partially recovered at POST-4 (−5.9%), and REC (−6.1%) **(figure 1C)**. The distal non-immobilised arm remained relatively unchanged throughout the intervention (2.8% POST-2, −2.2% POST-4, −1.3% REC) (**figure 1C**). For context, total, proximal, and distal LSTM changed by −2.7%, −5.2%, and 3.4%, respectively, following LLI in the same individual, whereas the non-immobilised leg remained largely unchanged (**supplementary figure 1A-C**) (4). Only distal leg mass recovered after REC (-0.1%) where total (−3%) and proximal (−4.3%) was not restored.

**Figure 1:**
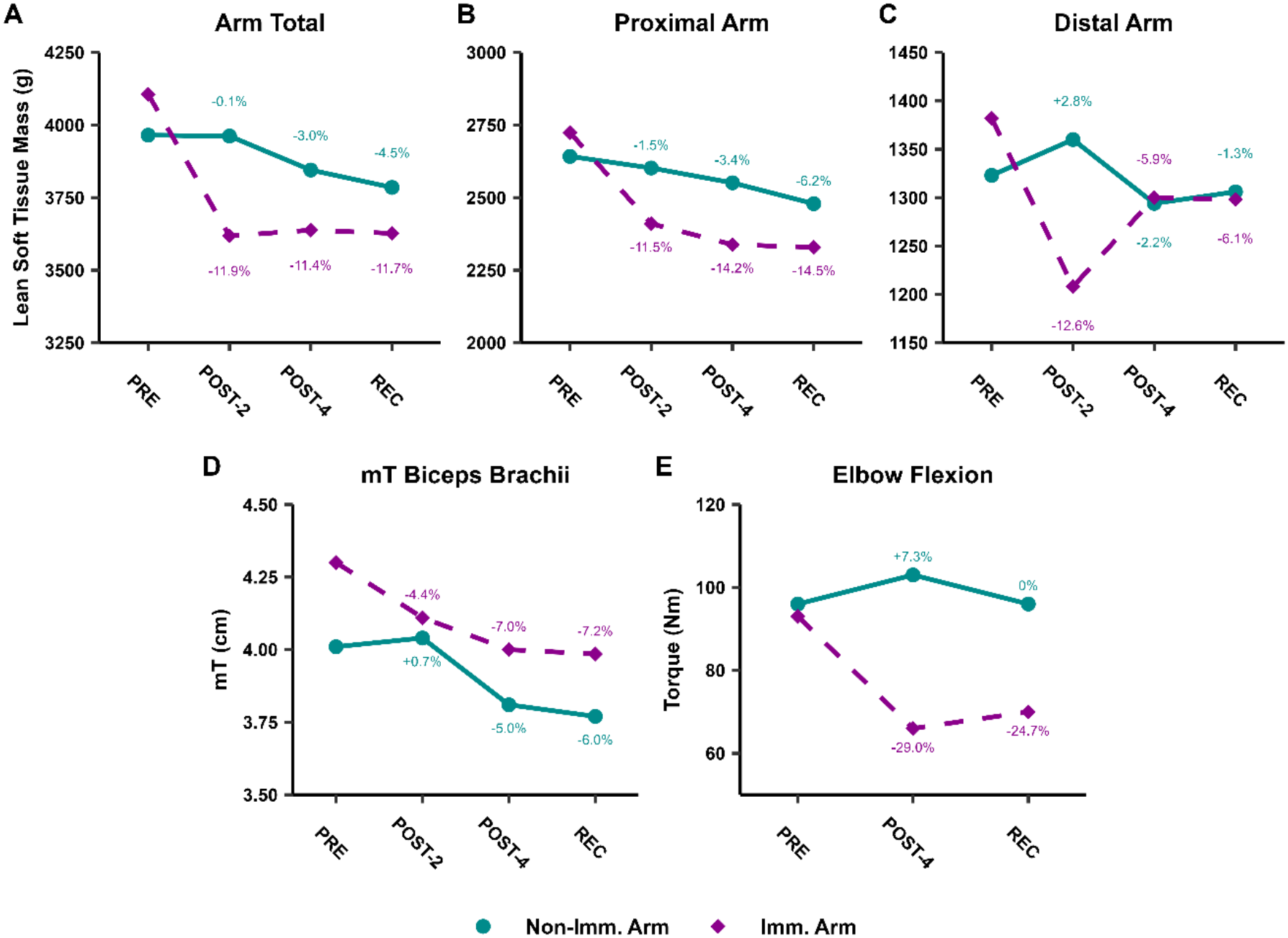
*In vivo* physiological responses to upper-limb immobilisation and recovery. Assessment of arm LSTM (**A–C**), muscle thickness (mT) (**D**), and elbow flexion muscle strength (**E**) at 2 and/or 4 weeks immobilisation (POST-2 and POST-4, respectively) and 8 weeks recovery (REC). Note that elbow flexion isometric maximal voluntary contraction (MVC) was not assessed at POST-2 (**E**). Data are shown for the immobilised (♦ dashed line) and non-immobilised (• solid line) limbs of the same participant.

#### Muscle thickness

There was a progressive decline in BB mT of the immobilised arm at POST-2 (−4.4%) and POST-4 (−7.0%), which was not restored after REC (−7.2%) (**figure 1D)**. The non-immobilised arm remained unchanged at POST-2 (0.7%) but declined modestly at POST-4 (−5.0%) and REC (−6.0%) (**figure 1D**). Assessment of VL mCSA as an alternative measure of muscle size in the leg demonstrated a −8.6% reduction at POST-2 following LLI, with partial recovery at REC (−5.9%). In contrast, the non-immobilised leg exhibited a smaller decline at POST-2 (−3.3%) and had recovered after REC (1.3%) (**supplementary figure 1D**).

#### Muscle strength

Elbow flexion MVC torque in the immobilised arm declined at POST-4 (−29%) and remained reduced after REC (−24.7%) (**figure 1E**). MVC of the non-immobilised arm increased slightly at POST-4 (7.3%) before returning to PRE levels during REC (**figure 1E**). Following LLI, knee extension MVC declined by 14% at POST-2 and partially recovered at REC (−6.6%) (**supplementary figure 1E**).

#### Cellular responses

Average fCSA in the immobilised arm declined by −32% at POST-2 and −33% at POST-4, only partially recovering after REC (−16%) (**figure 2A**). The non-immobilised arm demonstrated a smaller reduction at POST-2 (−11%), followed by progressive recovery at POST-4 (−3.5%) and after REC (4.8%) (**figure 2A**). For context, average fCSA declined by −20% following LLI with little recovery at REC (−15%) (**supplementary figure 1F**).

**Figure 2:**
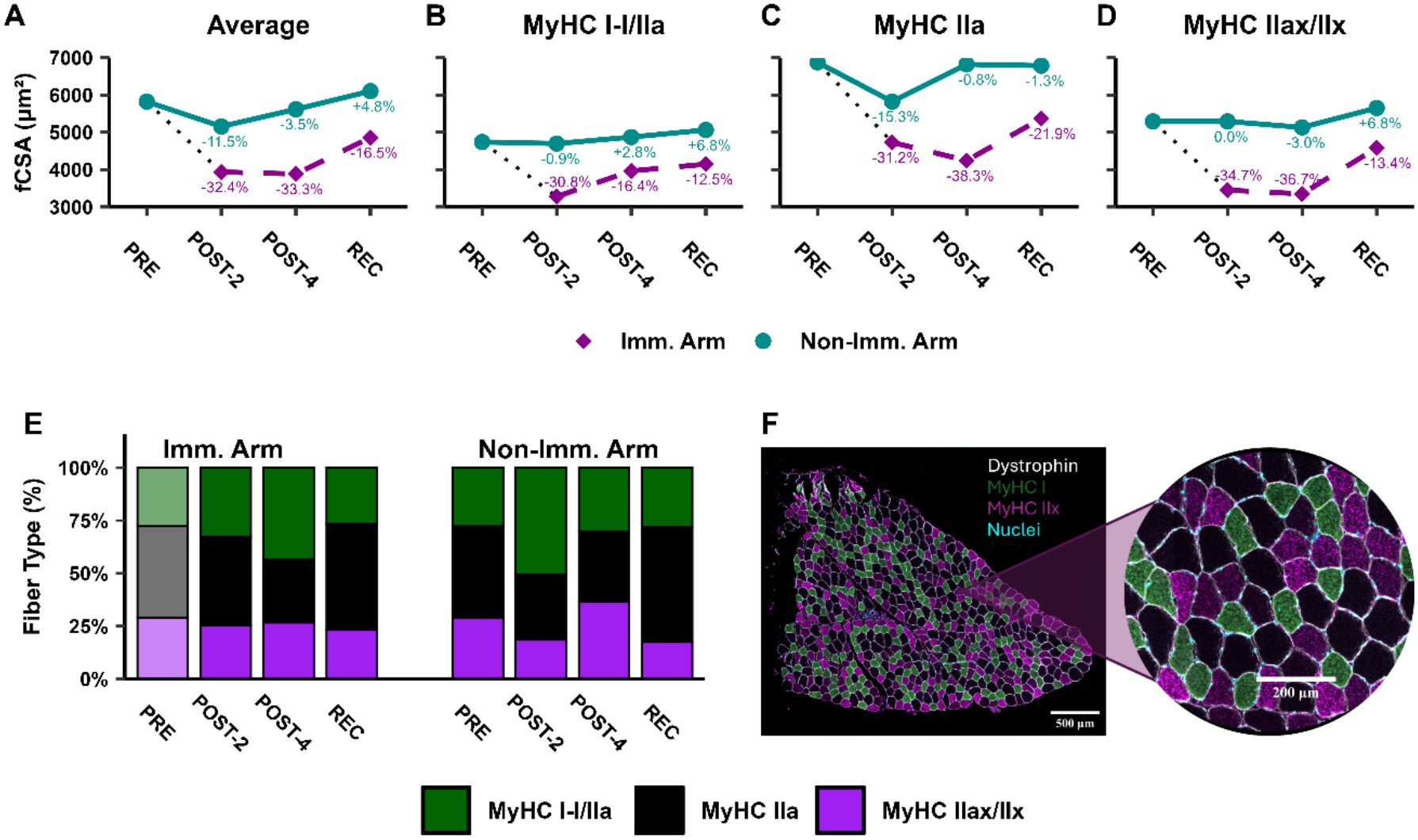
Myofibre cross-sectional area and fibre-type composition following upper-limb immobilisation. Fiber cross sectional area (fCSA) of average (**A**), MyHC I-I/IIa (including pure MyHC I and I/IIa hybrids) fCSA (**B**), pure MyHC IIa (**C**), and MyHC IIax-IIx (MyHC IIa/IIx hybrids and pure IIx) (**D**). Immobilised (♦ dashed line) and non-immobilised (• solid line) arms. (**E**) Fiber-type distribution in immobilised and non-immobilised limbs across timepoints. (**F**) Representative tile-scan microscopic (10×) image. White = dystrophin; green = MyHC I; magenta = MyHC IIx; cyan = nuclei.

MyHC I-I/IIa fCSA in the immobilised arm declined by −30.8% at POST-2, before only partially recovering by POST-4 (−16.4%) and REC (−12.5%) (**figure 2B**). In the non-immobilised arm, MyHC I-I/IIa fCSA was largely unchanged at POST-2 (−0.9%), before modestly increasing at POST-4 (2.8%) and REC (6.8%) (**figure 2B**). In the immobilised leg, MyHC I fCSA was reduced by −17% at POST-2 which partially recovered at REC (−8.3%) (**supplementary figure 1G**).

In the immobilised arm, pure MyHC IIa fibers revealed a −31% and −38% decline in fCSA at POST-2 and POST-4, respectively (**figure 2C**), while MyHC IIax/IIx fCSA similarly declined by −35% and −37%, respectively (**figure 2D**). Both fiber populations showed partial recovery following REC (**figure 2C-D**). In the non-immobilised arm, MyHC IIa fCSA initially declined by −15 % with no change in MyHC IIax/IIx fCSA at POST-2 (**figure 2C-D**). However, both MyHC IIa and IIax/IIx fCSA were similar to PRE-values thereafter (**figure 2C-D**). A similar pattern was observed in the immobilised leg, with a reduction in average MyHC II fCSA (−23%) which remained below baseline (−18%) at REC **(supplementary figure 1H)**.

In the immobilised arm, MyHC I-I/IIa fibre proportion increased from 28% at PRE to 33% at POST-2 and 44% at POST-4, before returning towards PRE-levels at REC (27%) (**figure 2E-F**). A similar pattern was observed following LLI, where MyHC I fibers increased from 36% at PRE to 43% at POST-2, before declining to 30% following REC (**supplementary figure 1I**). The increase in MyHC I-I/IIa fibre proportion was accompanied by a reciprocal reduction in MyHC IIa fibres during immobilisation, which largely normalised following recovery, whereas MyHC IIax/IIx fibre proportion remained relatively unchanged throughout. Specifically, MyHC IIa fibre proportion in the immobilised arm declined from 42% at POST-2 to 30% at POST-4, before increasing to 50% at REC. In contrast, MyHC IIax/IIx fibre proportion remained relatively stable throughout (**figure 2E**). In the immobilised leg, the proportion of MyHC II fibers decreased from 64% at PRE to 57% at POST-2, before increasing to 70% at REC (**supplementary figure 1I**). In the non-immobilised arm, the proportion of MyHC I-I/IIa fibers increased to 51% at POST-2 before returning towards PRE-levels at POST-4 (30%) and REC (28%). MyHC IIa similarly decreased to 31% and 33% at POST-2 and POST-4, respectively, before returning to 54% at REC. MyHC IIa/IIx initially decreased from 29% at PRE to 18% at POST-2, before rising to 36% at POST-4, and finally declining to 17% at REC (**figure 2E**).

#### Molecular perturbations Gene transcription

We next assessed a subset of genes exhibiting the largest expression changes following LLI (4). Of the 15 genes analysed in the immobilised arm, several were downregulated at POST-2 (*NMRK2, NR4A1, NR4A2, NR4A3, RRAD, CREB5, APLN, MXRA5)*, POST-4 (*NR4A2, CREB5*), and REC (*NR4A2, RRAD*). In contrast, others were upregulated at POST-2 (*PFKFB3*), POST-4 (*RRAD, CCDC136, MXRA5*), and REC (*PFKFB3, CREB5, CCDC136, APLN, ANKRD2, MXRA5*) (**figure 3A**). In the non-immobilised arm, transcriptional changes largely differed from the immobilised arm (**figure 3A**).

**Figure 3.**
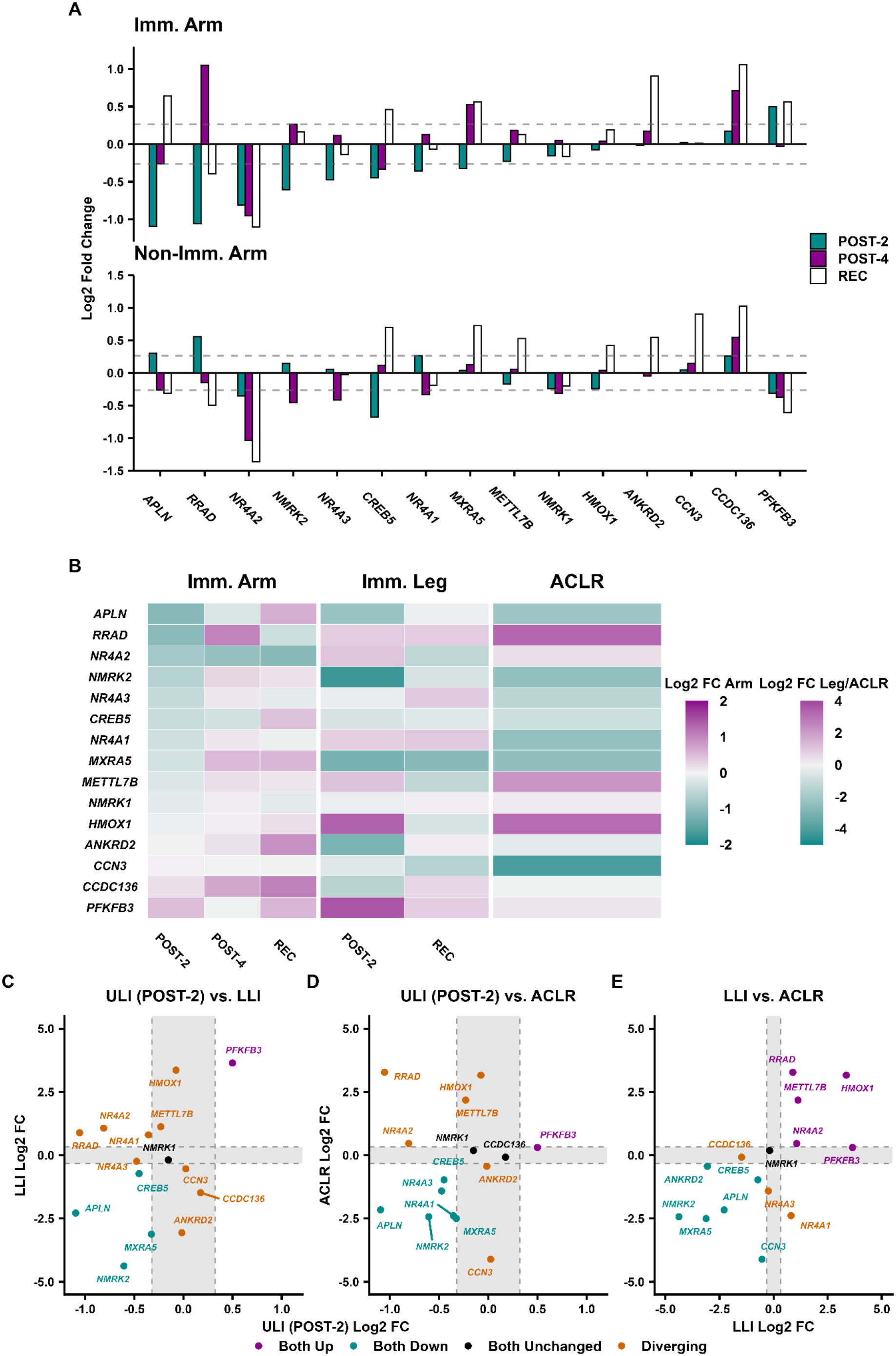
ULI-induced transcriptional responses and comparison with LLI and ACLR. **(A)** Gene transcription after immobilisation and recovery in response to ULI only. Dashed lines in bar graph indicate the thresholds used to define directional changes in gene expression. **B**) Heatmap summarising gene-expression responses across ULI timepoints and previously characterised LLI and ALCR data. (**C-E**) Comparison of gene-expression responses between ULI and LLI at POST-2 (**C**), ULI and ACLR (**D**), and LLI and ACLR (**E**). Data are representative of qualitative direction of change rather than quantitative differences in fold-change magnitude. ACLR data derived from Keeble et al. 2026 (11). Genes were classified as upregulated (fold change ≥1.2), downregulated (fold-change ≤0.8), or unchanged relative to PRE as previously reported (4).

Following 2 weeks of ULI, 5 genes (*NMRK2, PFKFB3, APLN, CREB5* and *MXRA5*) exhibited directional responses consistent with those previously observed following both LLI and ACLR, whereas the remaining 10 genes exhibited divergent or absent responses (**figure 3B-E**). The degree of concordance was generally lower at POST-4 and remained variable following recovery, suggesting substantial divergence in transcriptional responses between ULI, LLI, and ACLR despite analysis of genes previously identified as highly responsive to experimental disuse.

#### Mitochondrial content and oxidative capacity

In the immobilised arm, total OXPHOS content declined by 17% at POST-2 and 35% at POST-4 before partially recovering after REC (−13%) (**figure 4A**). The non-immobilised arm exhibited a similar but more modest response, declining by 8%, 17%, and 16% at POST-2, POST-4, and REC, respectively (**figure 4A**). OXPHOS content following LLI increased by 25% at POST-2 and remained elevated by 20% after REC (**supplementary figure 2A**). Further analysis of individual OXPHOS proteins following ULI revealed reductions in all 5 complexes, with only complexes II, III, and V recovering (**figure 4B**).

**Figure 4.**
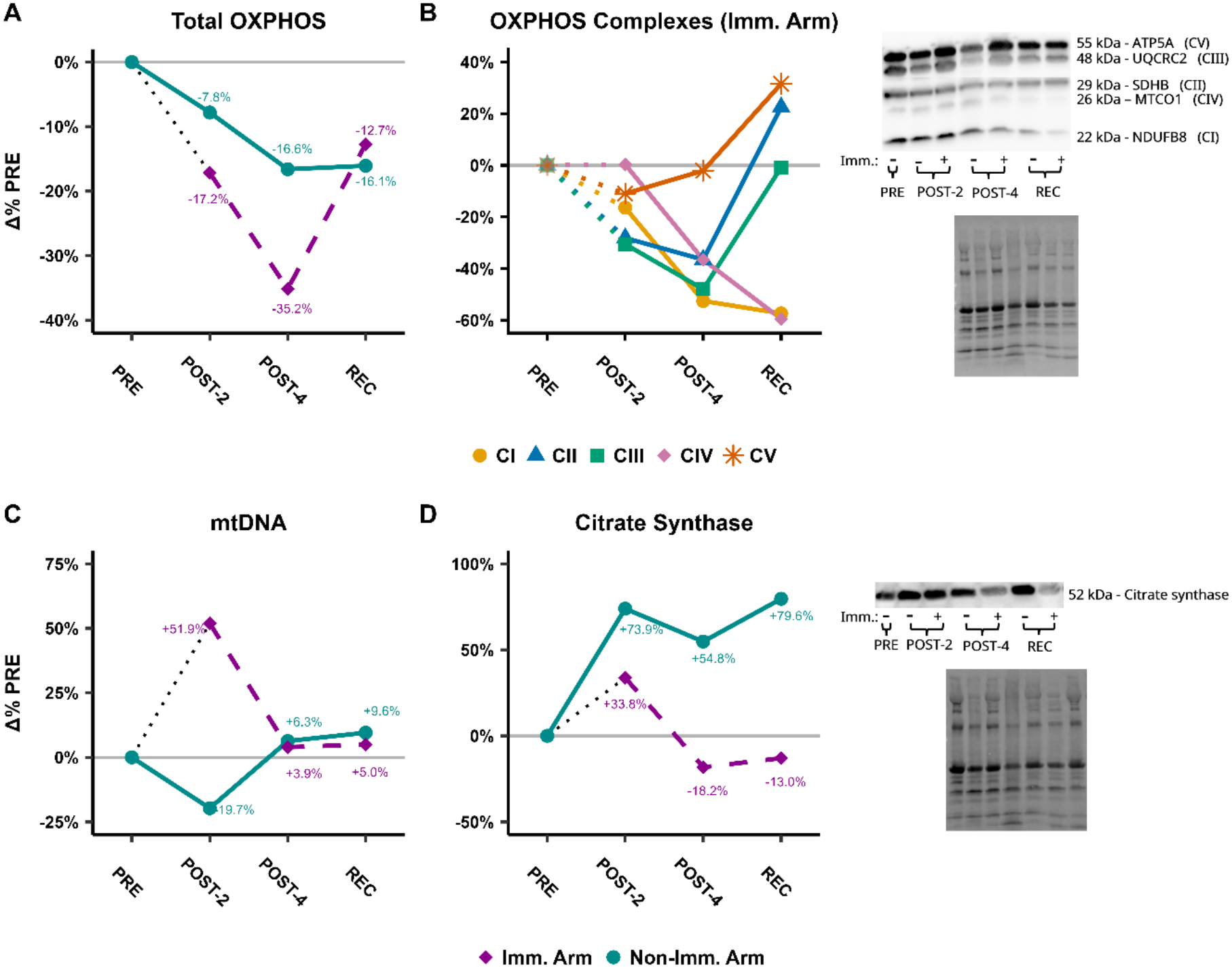
Mitochondrial responses following upper-limb immobilisation and recovery. **(A)** Total OXPHOS (average abundance of all ETC complexes I-V) and (**B**) individual OXPHOS complex protein content in the biceps brachii. Note that different OXPHOS blot images were merged due to longer exposure times required for detecting complex II-SDHB. (**C**) mtDNA copy number and (**D**) citrate synthase (CS) protein content. Data are expressed as % change relative to pre-immobilisation and shown for the immobilised (♦ dashed line) and non-immobilised (• solid line) arm across timepoints.

MtDNA copy number increased by 52% at POST-2 in the immobilised arm before returning towards PRE at POST-4 (4%) and REC (5%) (**Figure 4C**). In contrast to the immobilised arm, mtDNA content declined in the non-immobilised arm by 20% at POST-2 but increased at POST-4 (6%) and REC (10%) (**figure 4B**). During LLI, mtDNA content increased by 24% at POST-2, however returned to a 9% increase relative to PRE at REC (**supplementary figure 2B**).

Finally, CS content increased by 34% at POST-2, before declining at POST-4 (−18%) and after REC (−13%) (**figure 4D**). In the non-immobilised arm, CS content also increased at POST-2 (74%), POST-4 (55%), and REC (80%) (**Figure 4D**). In the immobilised leg, CS oppositely declined by 12% at POST-2 but increased by 28% at REC (**supplementary figure 2C**).

## Discussion

To our knowledge, this case study is the first study to comprehensively characterise the physiological, cellular, and molecular responses to ULI following Type II SLAP repair. ULI was associated with substantial reductions in LSTM, myofibre size, and muscle strength that did not fully recover after 8 weeks of postoperative rehabilitation. Comparison with previously characterised LLI responses in the same individual, and with findings reported following ACLR, provides important clinical context for interpreting these adverse SkM responses.

### Substantial atrophy and incomplete recovery

Surgical-associated ULI resulted in substantial losses of LSTM, muscle fCSA, and strength as well as a reduction in muscle thickness. Within-subject comparison at 2 weeks of immobilisation revealed a considerably greater loss of arm LSTM (−12%), and fCSA (−32%) following ULI than LLI in the same individual (−4% and −20%, respectively) (4). The elbow flexion strength deficit after ULI (−29%) also appeared greater than the knee extension strength deficit after LLI (−14%), albeit strength was assessed at 4 weeks post-ULI rather than 2 weeks as with LLI. The greater magnitude of atrophy observed following ULI likely reflects a combination of factors, including the longer duration of immobilisation and the surgical-associated inflammatory and rehabilitation responses (18, 19). Although these factors limit direct comparison with LLI, the within-subject nature of the dataset provided a unique opportunity to examine how postoperative ULI differs from experimental LLI in the same individual.

In a clinically relevant comparison, these losses also exceeded those reported following ACLR for LSTM (∼2-4%, 20, 21) and fCSA at 1 week (∼15%) and 4 months (∼20%) post-ACLR (12) with strength deficits ∼5 weeks post-ACLR (∼25 to 54%) comparable to 4 weeks ULI (-29%) (22). Losses after surgery-associated ULI herein also exceeded those previously reported after experimental ULI for LSTM (∼3.4% after ∼21 days) and elbow flexion strength (∼18% after 18 days) (5, 9). Nonetheless, these comparisons should be interpreted cautiously due to differences in immobilisation duration, rehabilitation constraints, and the muscle groups examined. Importantly, however, the present study remains unique in providing a within-subject comparison between postoperative ULI and experimental LLI, while comparison with ACLR provides additional clinical context regarding surgery-associated disuse.

Finally, 8 weeks post-operative rehabilitation failed to fully restore the loss of LSTM (−12%), fCSA (−17%), and muscle strength (−25%). It is important to note the participant was restricted from undertaking intense resistance training during recovery from ULI, potentially limiting the restoration of muscle size and strength by preventing a return to normal habitual activity. Nevertheless, incomplete recovery has frequently been reported over weeks and months following ACLR, with some studies indicating lack of recovery after ∼1-year post-ACLR (12, 22, 23) and ∼2 years following rotator cuff repair (24). The incomplete recovery is likely multifactorial, reflecting both the clinical nature of the intervention and the prolonged period of immobilisation preceding recovery. Future studies should therefore examine recovery beyond 8 weeks post-immobilisation to determine the longer-term trajectory of restoration.

### Molecular perturbations

Few genes exhibited directional changes consistent with those previously observed following LLI in the same individual (4), suggesting a predominantly divergent transcriptional response between ULI and LLI. These differences may partly reflect the pathological context of surgery-associated disuse, where ALCR is associated with greater transcriptional perturbations than experimental LLI, with only 16% differentially expressed genes shared between ACLR and LLI (11). Comparison of the present qPCR data with RNA-seq data derived from Keeble et al., (11) identified greater directional concordance of change between LLI and ACLR compared to ULI and ACLR, suggesting that muscle-specific and methodological factors may contribute to the transcriptional response. However, given the limited number of genes examined, differing analytical approaches, and the single-participant design, these comparisons should be interpreted cautiously. Notably, five genes (*NMRK2, PFKFB3, APLN, CREB5, MXRA5*) exhibited changes in the same direction across all ULI, LLI, and ACLR datasets, providing promising universal candidates for disuse atrophy, regardless of model of disuse employed.

OXPHOS and CS protein content declined following ULI, both of which partially recovered during rehabilitation. Similar reductions in markers of oxidative capacity have been observed following ACL injury and surgery (13, 25). Following LLI, OXPHOS content increased, whereas CS decreased. Mitochondrial DNA copy number increased following both ULI and LLI returning towards pre-immobilisation levels with recovery. Although disuse atrophy is associated with alterations in oxidative metabolism and mitochondrial biology (4, 11), the present findings suggest that the direction and magnitude of these responses may depend on both the intervention and the clinical context in which disuse occurs. Importantly, changes in OXPHOS and CS content or mtDNA copy number do not directly establish changes in mitochondrial respiratory function. Future studies incorporating direct assessments of mitochondrial function to determine the functional significance are therefore required.

Overall, surgery-associated ULI was accompanied by broad transcriptional changes and alterations in mitochondrial markers, with several responses differing from those observed following experimental LLI. Together, these findings highlight the importance of considering the pathological and clinical context when interpreting molecular responses to disuse and may help explain why surgery-associated ULI and experimental LLI produced divergent molecular adaptations despite being studied within the same individual.

### Limitations and future directions

Although the single-subject design provided a unique opportunity to compare surgery-associated ULI and experimental LLI, differences in physical state, immobilisation device, duration of disuse, and restrictions during postoperative recovery likely contributed to discrepancies in the magnitude of atrophy and recovery between models. Differences in fibre-typing and gene transcription methodologies across datasets may also have influenced the apparent differences observed. Future studies should directly compare ULI and LLI under non-pathological conditions, with time-matched disuse and recovery periods and consistent methodological approaches. Nevertheless, the pathological context of the present case provides clinically relevant insight into muscle atrophy and recovery following surgery-associated disuse. Another limitation involves the use of the non-immobilised arm as a comparator for fCSA and molecular measurements, as sampling the immobilised arm was avoided to prevent interference with surgical procedures. However, similarities in pre-immobilisation LSTM and strength cannot establish similarities in fCSA or molecular characteristics between arms. Future studies should therefore incorporate same limb preoperative and postoperative assessments. The observed increase in MyHC I-I/IIa fibre number differed from the classical MyHC IIa-to-IIx transition commonly reported following disuse. Given the single-case design, use of the contralateral arm as the PRE comparator, and the inherent sampling variability associated with serial muscle biopsies, methodological and biological variation should be considered when interpreting these data. Nevertheless, a similar increase in MyHCI fibres was observed following LLI. The substantial increases in CS content and the proportion of MyHC I-I/IIa fibres in the non-immobilised arm suggest considerable methodological variability, which should be considered when interpreting changes in these parameters in the immobilised arm. Finally, these findings are restricted to a single individual and studies across larger cohorts are required to establish the broader clinical relevance.

## Conclusion

Surgery-associated ULI following repair of a type II SLAP tear resulted in substantial muscle atrophy with incomplete recovery after 8 weeks of postoperative rehabilitation. Within-subject comparison with previously characterised experimental LLI provided a unique contextual reference, revealing more pronounced atrophy following ULI, together with divergent transcriptional and mitochondrial-associated responses. Despite the single-subject design, these findings emphasise the importance of considering the clinical context of disuse-induced maladaptation.

## Acknowledgements

This work was conducted at the Norwegian School of Sciences (NIH). We thank Tormod S. Nilson and Siri T.Dalen (NIH) for assistance with muscle biopsies and muscle tissue processing and, Rune Enger (University of Oslo) for serving as the medical lead for the human biopsy procedures. We also thank Professor Christopher Fry and Dr. Alex Keeble (University of Kentucky) for providing RNA-seq gene lists used for comparison of transcriptional responses with ACLR. The lower-limb immobilisation study was funded by The Research Council of Norway (RCN) (project number: 314157) awarded to Adam P. Sharples.

## Conflicts of interest

One of the authors was also the participant during this present case study. Although the participant was involved in the study design, all testing procedures and subsequent analysis were performed blinded by co-authors.

