## Supplementary Files for "Upper-limb immobilisation following shoulder surgery induces substantial skeletal muscle atrophy and incomplete recovery: a clinical case study"

**Supplementary Table 1:** immunohistochemistry (IHC) and Western blot (WB) antibodies

| Application | Antibody | Supplier (cat. #) | Concentration |
| --- | --- | --- | --- |
| *IHC (1º)* | anti-dystrophin | Abcam (ab15277) | 1:500 |
| | BA-F8/anti-MHCI | DSHB | 1:100 |
| | 6H1/anti-MHCIIX | DSHB | 1:50 |
| | DAPI | Thermo Fisher (P36935) | in mountant |
| *WB (1º)* | OXPHOS | Abcam (ab110413) | 1:500 |
| | CS | Abcam (ab96600) | 1:4000 |
| *IHC (2º)* | GaR IgM (H+L) (Alexa Fluor 488) (for MyHC IIx) | Thermo Fisher (A10680) | 1:200 |
| | GaR IgG (H+L) (Alexa Fluor 633) (For dystrophin) | Thermo Fisher (A21070) | 1:200 |
| | GaM IgG2b (Alexa Fluor 594) (For MyHC I) | Thermo Fisher (A21145) | 1:200 |
| *WB (2º)* | GaM IgG (H+L) HRP (for OXPHOS) | Thermo Fisher (31430) | 1:30000 |
| | GaR IgG (H+L) HRP (for CS) | Cell Signaling Technology (7074) | 1:3000 |

**Supplementary Table 2:** Biceps brachii muscle fiber counts ($n$ = 2431 total fibers) for fiber cross-sectional area (fCSA) and fiber type composition analyses.

| Fiber type | Pre-immobilisation (PRE) | 2 weeks immobilisation (POST-2) | 4 weeks immobilisation (POST-4) | Recovery (REC) |
| --- | --- | --- | --- | --- |
| MyHC I-I/IIa | 181 | 184 | 282 | 177 |
| MyHC IIa | 282 | 237 | 160 | 307 |
| MyHC IIax/IIx | 192 | 142 | 143 | 144 |

*MyHCI-IIa = pure MyHC I and I/IIa hybrid fibers; MyHC IIa = pure IIa fibers; MyHC IIax-IIx = MyHC IIa/IIx hybrid and pure IIx fibers.*

**Supplementary Table 3:** qPCR primers

| | | RNA | |
| --- | --- | --- | --- |
| **Gene name** | | **Primer sequence (5' - 3')** | **Product length (bp)** |
| *RPL13a* | Forward | GGCTAAACAGGTACTGCTGGG | 105 |
| | Reverse | AGGAAAGCCAGGTACTTCAACTT | |
| *NMRK2* | Forward | AGCTCTTCCGTGAAGTCCTG | 62 |
| | Reverse | TGATTCCTGGGACCGGTTCA | |
| *NMRK1* | Forward | AAATGTTGCTCCATACCATCCC | 70 |
| | Reverse | CTGCAGCTCCTAGTAATGCT | |
| *NR4A1* | Forward | GGTGACCCCACGATTTGTCT | 104 |

| | | | |
|---|---|---|---|
| | Reverse | GGCTTATTTACAGCACGGCG | |
| *NR4A2* | Forward | TGCTTGTACCAAATGCCCCT | 85 |
| | Reverse | GGCTGTGTTGCTGGTAGTTG | |
| *NR4A3* | Forward | GACGTCGAAACCGATGTCAC | 116 |
| | Reverse | TTTGGAAGGCAGACGACCTC | |
| *CCN3* | Forward | TGCGGCCCTGTGAACAAGAG | 120 |
| | Reverse | TGTGCAGGCTGGTGCAGTTCT | |
| *ANKRD2* | Forward | ATGGACTTGCTGGTGCTGGAGG | 165 |
| | Reverse | GCGTTTCTTCCGCAGCTCGATG | |
| *APLN* | Forward | ATGAATCTGCGGCTCTGCGTG | 112 |
| | Reverse | TGCCGTCTTCCAGCCCATTC | |
| *MXRA5* | Forward | TCGGAACATGCCGCTTCTGG | 154 |
| | Reverse | TGCACACAACTGACCGCCTTC | |
| *CREB5* | Forward | CCCGGAACTCACCAGCTTAG | 116 |
| | Reverse | GTGGAAGGTGCCTGAGTGAT | |
| *CCDC136* | Forward | AGGAGAGCAACAGCAGCCTCAC | 177 |
| | Reverse | GCTGCTGCCGTAACAACTGC | |
| *HMOX1* | Forward | CACGCATGGCTCAAAAACCA | 84 |
| | Reverse | TCCTGGCTCAGCCTCAAATG | |
| *METTL7B* | Forward | ACTCTGGTGCTGTGCTCTGTGC | 134 |
| | Reverse | TGCCACATGAAGGCCCAGCTTC | |
| *PFKFB3* | Forward | ACCTCAACTGGATTGGCGTCCC | 115 |
| | Reverse | ATGGCTTCCTCATTGTCGGGGC | |
| *RRAD* | Forward | TGGGCAACAAGAGCGACCTG | 148 |
| | Reverse | TGGCGCACGACACCTTCAAAC | |
| | | **DNA*** | |
| **Gene name** | | **Primer sequence (5' - 3')** | **Product length (bp)** |
| DLOOP | Forward | CATCTGGTTCCTACTTCAGGG | 106 |
| | Reverse | CCGTGAGTGGTTAATAGGGTG | |
| *MT-CYB* | Forward | GCCTGCCTGATCCTCCAAAT | 132 |
| | Reverse | AAGGTAGCGGATGATTCAGCC | |
| *HBB* | Forward | CAGGTACGGCTGTCATCAGTTAG | 185 |
| | Reverse | CATGGTGTCTGTTTGAGGTTGCT | |
| *B2M* | Forward | TGCTGTCTCCATGTTTGATGTATCT | 86 |
| | Reverse | TCTCTGCTCCCCACCTCTAAGT | |
| *MT-RNR2* | Forward | GGGGCGACCTCGGAGCAGAA | 213 |
| | Reverse | ATAGCGGCTGCACCATCGGGA | |

* mtDNA / gDNA primers are derived from (26)

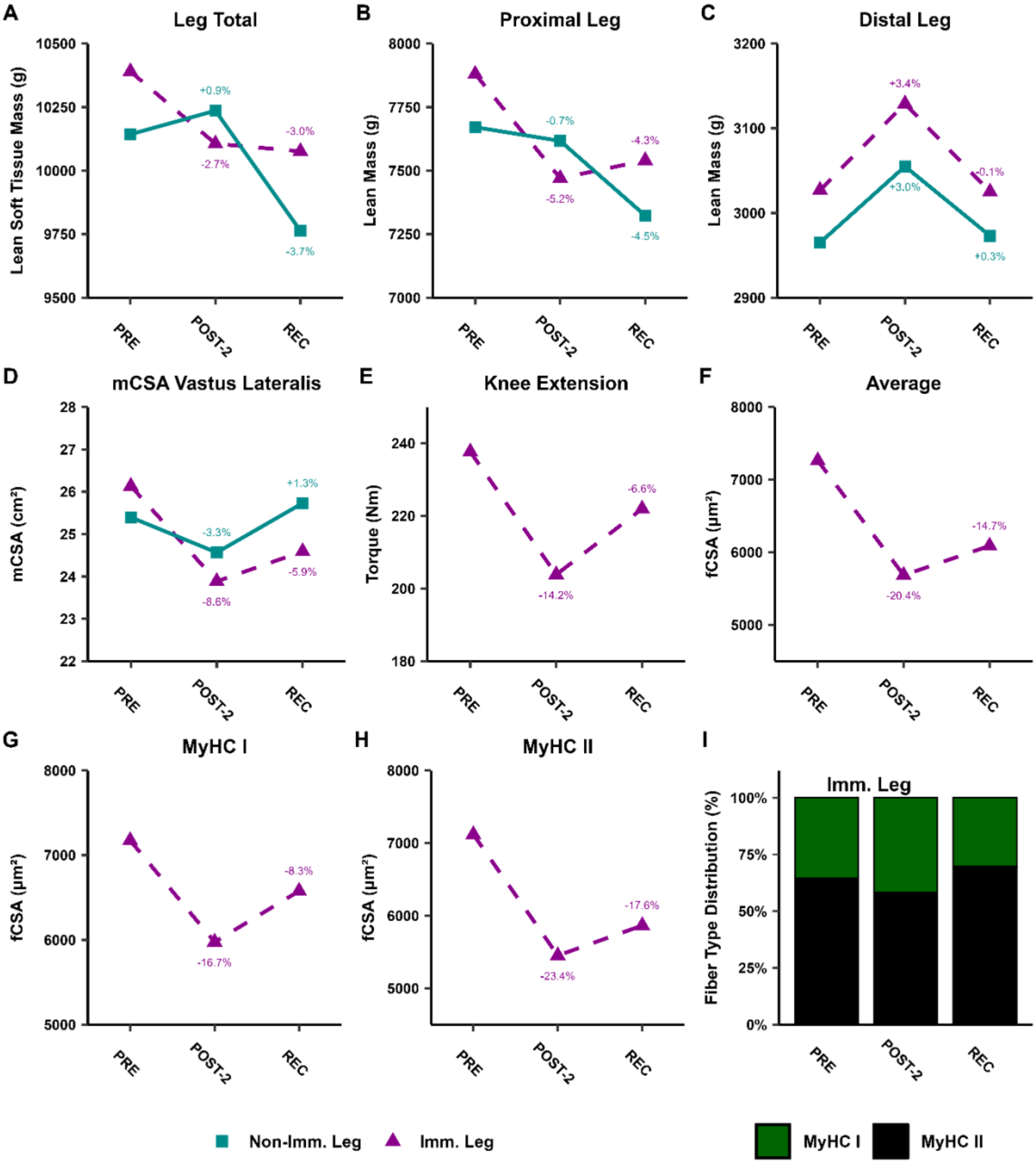


**Supplementary figure 1: Physiological and myofibre adaptations following lower-limb immobilisation and recovery.** Assessment of leg LSTM (**A–C**), vastus lateralis (VL) muscle cross-sectional area (mCSA) (**D**), knee extension strength (**E**), average fibre cross-sectional area (fCSA) (**F**) fCSA of slow MyHC I fibres (**G**) and average fast MyHC II fCSA (**H**), and fibre type distribution (**I**) during 2 weeks lower-limb immobilisation (POST-2) and 8 weeks recovery (REC). Green bars represent MyHCI-I/IIa fibres, black bars depict MyHCIIa-IIa/x-IIx fibres (**I**). Data are shown for the immobilised (▲ dashed line) and non-immobilised (■ solid line) limbs.

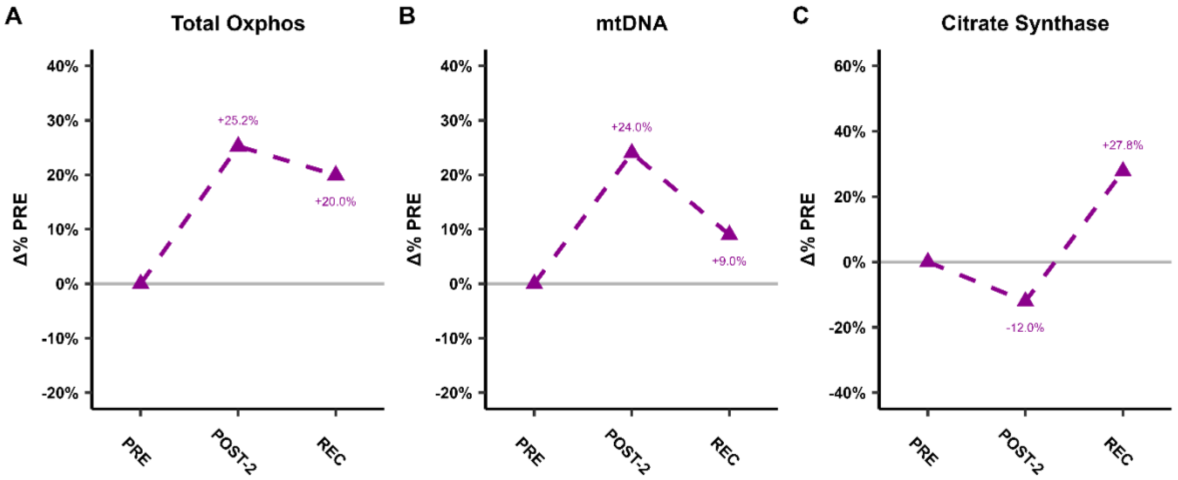


**Supplementary figure 2. Mitochondrial responses following lower-limb immobilisation and recovery.** (**A)** Total OXPHOS protein content in vastus lateralis, calculated as the average abundance of all ETC complexes I-V. (**B**) mtDNA copy number and (**C**) Citrate synthase (CS) protein content. Data are expressed as % change relative to pre-immobilisation (PRE) across timepoints. Data derived from Turner et al., (2026) (4).
